# Seeing time’s arrow: A cerebello–cortical network distinct from duration timing in humans

**DOI:** 10.64898/2026.12.09.771980

**Authors:** Nao Hanyu, Reiji Tanaka, Kei Watanabe, Shigeru Kitazawa

## Abstract

Humans have long held a deep conviction that time flows only one way, although reversed events were never part of ordinary experience. The neural basis of this sense of time’s arrow remains unknown. We used functional MRI to compare judgments of temporal direction with judgments of duration while participants viewed natural videos. Direction judgment preferentially recruited a right temporoparietal–left cerebellar network, whereas duration judgment engaged a more bilateral cortico-subcortical timing system. For events whose reversal was readily detectable, reversed playback additionally enhanced activity in bilateral middle/inferior temporal cortex (MTG/ITG), supramarginal/inferior parietal cortex (SMG/IPG), frontal cortex, and the left posterior cerebellum. Critically, even when replay direction was irrelevant to the task and participants had never been instructed to judge it, reversal-sensitive activity persisted only in bilateral MTG/ITG. Thus, MTG/ITG may automatically signal departures from event states predicted from past experience, whereas SMG is recruited when such mismatches are explicitly used to judge temporal direction. We therefore propose that the human percept of time’s arrow emerges in SMG from mismatch signals generated upstream in MTG/ITG.

**Significance Statement:** People knew long before movies existed that events have a natural direction: spilled water does not return to a glass. Yet how the brain creates this sense of time’s arrow is unknown. We found that temporal cortex detects clear reversals in natural videos even when people are not asked about direction, whereas supramarginal cortex is additionally recruited when they explicitly judge whether events run forward or backward. We propose that MTG/ITG detects departures from event states predicted from past experience and that SMG uses these signals to construct an explicit percept of temporal direction. The human percept of time’s arrow may therefore emerge in SMG.

---

“It is no use crying over spilt milk” expresses a deeply ingrained belief that time flows in one direction. Eddington called this irreversible direction the “arrow of time,” noting that reversing it would make the external world appear nonsensical (1). Natural event sequences are statistically asymmetric, and this asymmetry may help us anticipate what happens next, as discussed by Carvalho and Kriegeskorte (2). How does the brain recognize this direction in natural events?

In a previous psychophysical study, observers judged whether short videos of everyday scenes were played forward or in reverse (3; Fig. 1A). They frequently misclassified reversed videos as forward, but rapidly detected reversal in a limited set of scenes involving forward motion, free fall, diffusion or explosion, and manual division or addition. We proposed that the brain predicts how agents, objects, and materials normally behave, and that prediction errors generated when these expectations are violated provide evidence for reversal (Fig. 1B). Vision–language models tested on the same stimuli performed substantially below humans, even for events that humans judged rapidly and accurately, despite being able to describe the scene content (4). Recognizing what is happening in a scene may therefore be insufficient: judging time’s arrow may require evaluating how its states evolve against learned event dynamics.

**Fig. 1.**
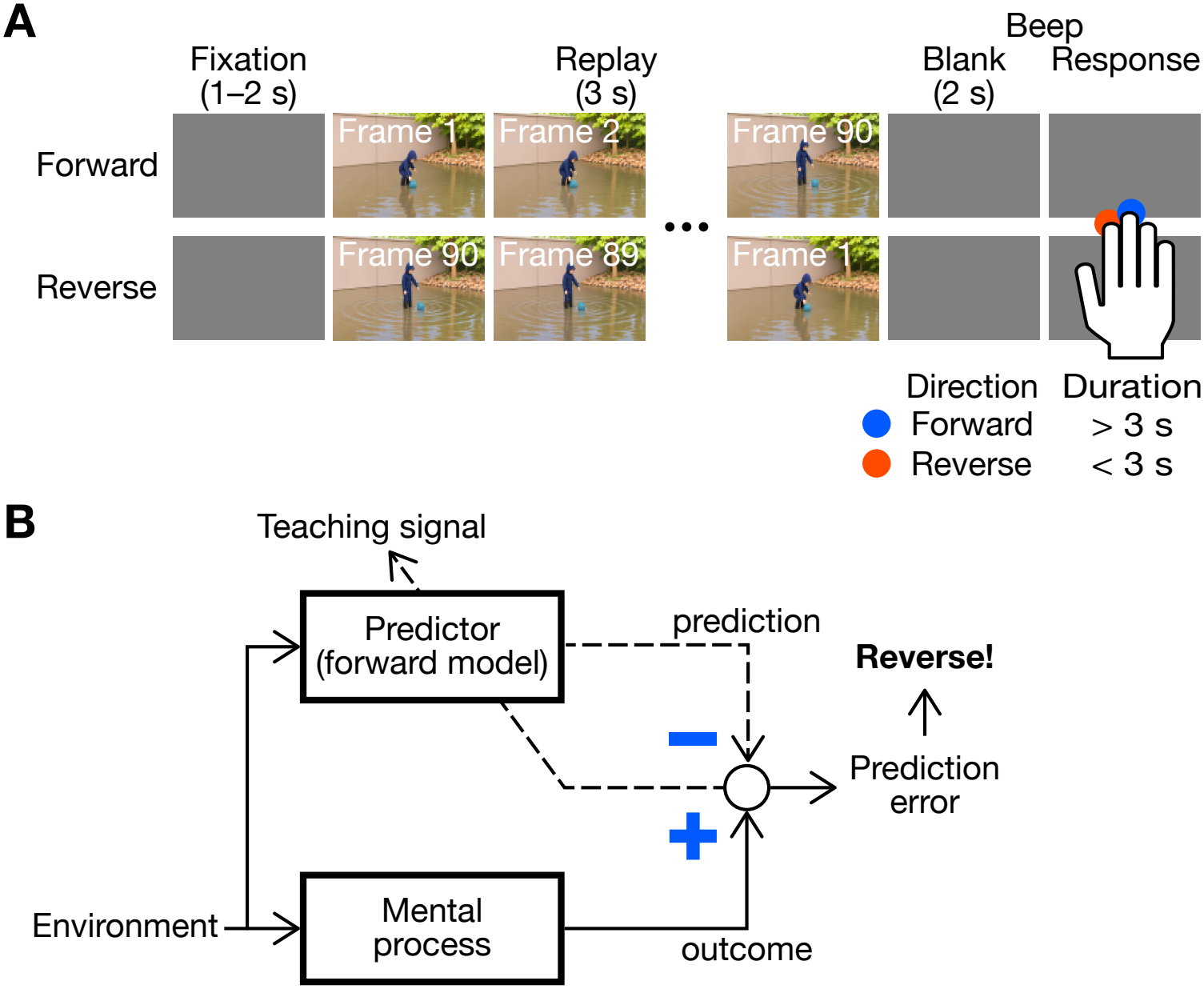
Experimental task and conceptual prediction-error model. (A) Each trial comprised fixation (1–2 s), a 3-s video played forward or in reverse, a 2-s blank interval, and a beep prompting a button response. The frames shown are computer-generated illustrations inspired by the original video, rather than actual stimulus frames. Separate groups judged replay direction or whether duration was longer or shorter than 3 s. (B) Conceptual model: a predictor estimates how an event will unfold. A mismatch between the predicted and observed outcome provides evidence for reversal and may serve as a teaching signal.

Here, we tested this hypothesis using functional MRI (fMRI). We asked whether internal models, originally characterized in sensorimotor prediction and closely associated with the cerebellum, contribute to judging the temporal direction of external events. In the forward-model framework, the cerebellum predicts sensory outcomes and compares them with actual outcomes, allowing prediction errors to be generated when the two diverge (5, 6). Importantly, cerebellar predictive functions appear to extend beyond self-generated movement: cerebellar activity is modulated during action observation and by visual and motor familiarity, and cerebello-cortical interactions have been implicated in visuokinesthetic and biological-motion processing (7–10). These findings raise the possibility that cerebellar internal models also predict how events in the external world should unfold.

To distinguish temporal direction from duration, two groups viewed identical videos and performed either a forward/reverse judgment or a longer/shorter judgment. Duration timing engages supplementary motor, basal ganglia, and thalamic systems (11–14). Comparing the two tasks therefore allowed us to isolate neural systems preferentially recruited for judging time’s direction and to distinguish them from established systems for duration timing. We further compared clearly detectable reversed events with their forward counterparts to identify activity associated with the prediction errors hypothesized in Fig. 1B. Importantly, the same contrast was also examined in the duration group, whose participants had never been instructed to judge replay direction, to test whether such prediction-error-related activity arose automatically, independent of explicit direction judgment.

## Results

### Direction judgments were accurate for evident videos but biased for ambiguous videos

Participants viewed 66 evident and 54 ambiguous videos selected using independent behavioral data (3). In the direction group (n = 16), evident videos clustered near perfect forward/reverse discrimination, whereas ambiguous videos were frequently judged as forward regardless of replay direction (Fig. 2A). Most evident videos yielded d′ values above 2, while ambiguous videos had values centered near zero (Fig. 2B). Forward response bias was strong for ambiguous videos but weak for evident videos (Fig. 2C), reproducing the previously reported behavioral pattern (3). The duration group (n = 16) judged whether each video was longer or shorter than 3 s, although every video lasted exactly 3 s. Across the 240 video-by-direction conditions, the number of “longer” responses was centered near 8 of 16 participants but departed from a binomial distribution with p = 0.5 (*χ*²(8) = 78, *P* = 1.5 × 10^-13^; Fig. 2D). Thus, responses varied beyond the specified random-response expectation. Median reaction times measured from the response cue did not differ significantly between groups (Wilcoxon rank-sum test, P = 0.56; Fig. 2E).

**Fig. 2.**
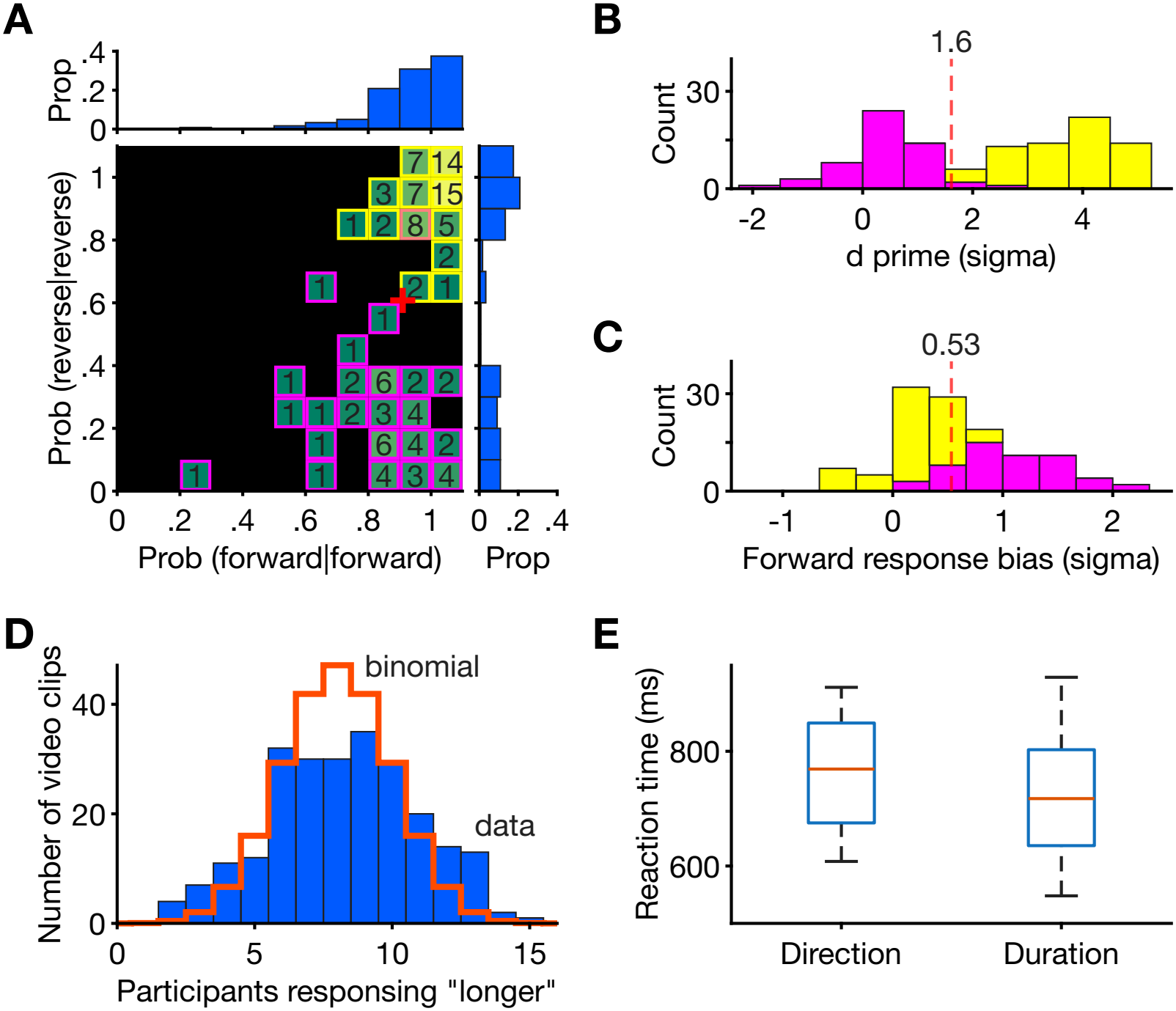
Behavioral performance. (A) Distribution of *p*(forward|forward) and *p*(reverse|reverse) across clips. Videos were classified as evident (*n* = 66) or ambiguous (*n* = 54) based on our previous behavioral study (3). The present direction group largely reproduced this classification, with evident videos clustering near the upper-right corner (yellow cells) and ambiguous videos occupying lower-performance cells (magenta cells). One cell (0.9, 0.6) contained both evident and ambiguous videos and are shown with an overlapping yellow and magenta outline. Numbers indicate the number of videos in each cell. The red cross marks the mean probabilities across clips, (0.91, 0.61). (B, C) Distributions of *d′* (B) and forward response bias (C). Evident and ambiguous videos are shown in yellow and magenta, respectively. Vertical lines indicate *d′* (1.6) and forward response bias (0.53) calculated at the cross point in (A). (D) Number of participants giving a “longer-than-3-s” response for each video-by-direction condition; the overlaid distribution (orange) is the binomial expectation for n = 16 and p = 0.5. (E) Participant median reaction times measured from beep onset in the direction and duration groups (n = 16 each).

### Direction judgment preferentially recruited right temporoparietal cortex and left posterior cerebellum

The *Direction > Duration* contrast identified three clusters: right angular/inferior parietal cortex (AG/IPG), right middle/inferior temporal cortex (MTG/ITG), and left cerebellar Crus I/II (Fig. 3A–C; SI Appendix, Table S1). The opposite contrast identified left supplementary motor/superior frontal and bilateral occipitotemporal regions, including the lingual, fusiform, and middle occipital gyri, but no cerebellar cluster (Fig. 3D–F; SI Appendix, Table S3). Thus, direction judgment preferentially recruited a network involving the right cerebral cortex and left cerebellum.

**Fig. 3.**
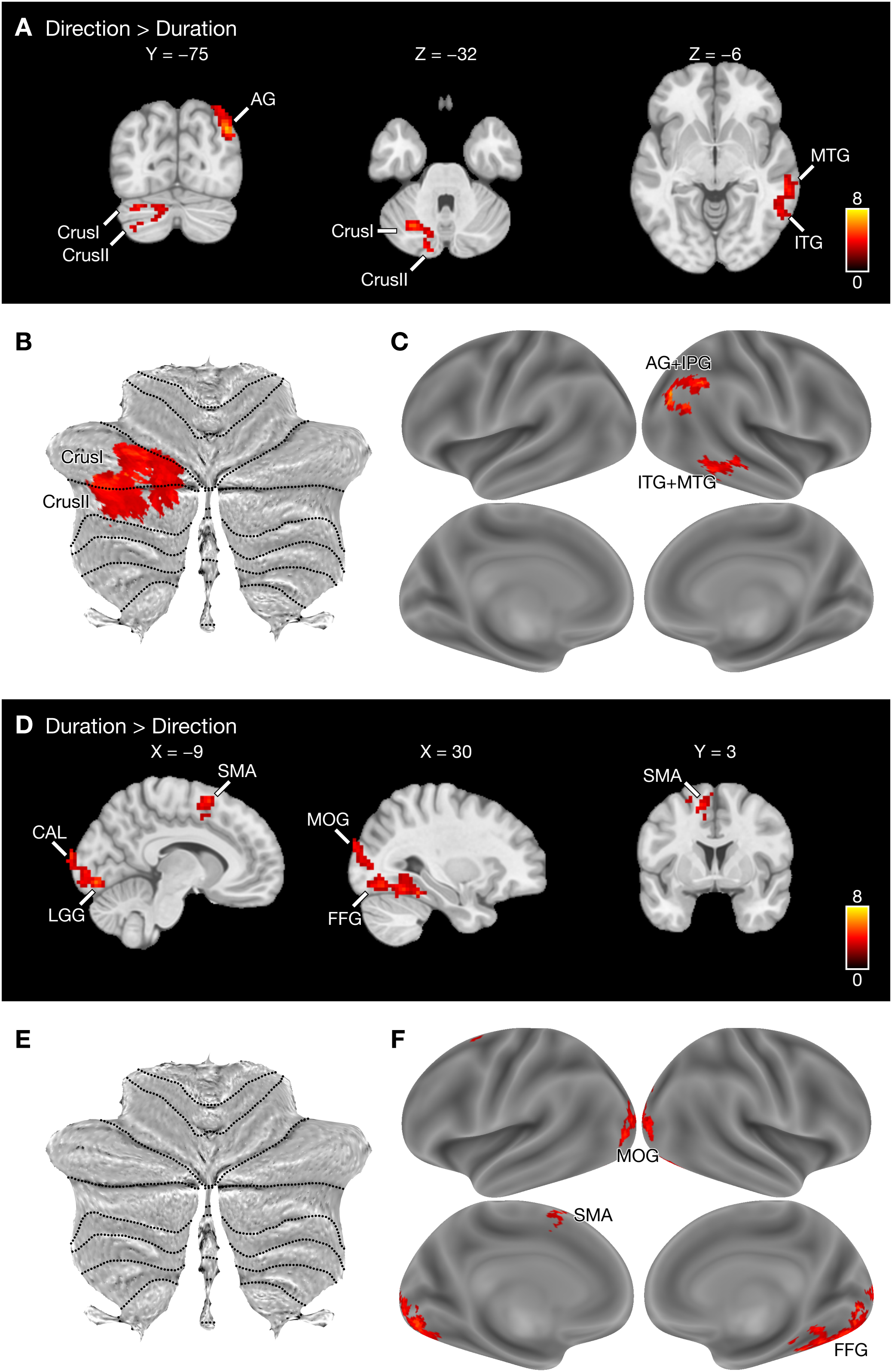
Preferential recruitment during direction and duration judgment. (A–C) *Direction > Duration*: representative slices (A), cerebellar flatmap (B), and inflated cortical surfaces (C). (D–F) *Duration > Direction*, displayed in the same formats. The same *t*-value color scale (0–8) was used throughout, with scales shown in (A) and (D). Direction judgment preferentially recruited right AG/IPG and MTG/ITG and left cerebellar Crus I/II. Duration judgment preferentially recruited supplementary motor and occipitotemporal cortex. Corresponding cluster statistics are provided in SI Appendix, Tables S1 and S3. Coordinates are in millimeters in MNI152NLin2009cAsym space.

### The tasks shared frontal–insular activity but differed in posterior and subcortical recruitment

The *Direction > 0* and *Duration > 0* maps extended beyond the between-task contrasts and overlapped in right inferior frontal cortex and bilateral anterior insula (yellow in Fig. 4A–C; SI Appendix, Tables S2 and S4). Duration-related activity additionally included the thalamus, red nucleus, and substantia nigra. Direction judgment recruited a broad left posterior cerebellar territory spanning Crus I/II and lobule VIIb, whereas duration-related cerebellar activity was restricted in right lobule V (Fig. 4B).

**Fig. 4.**
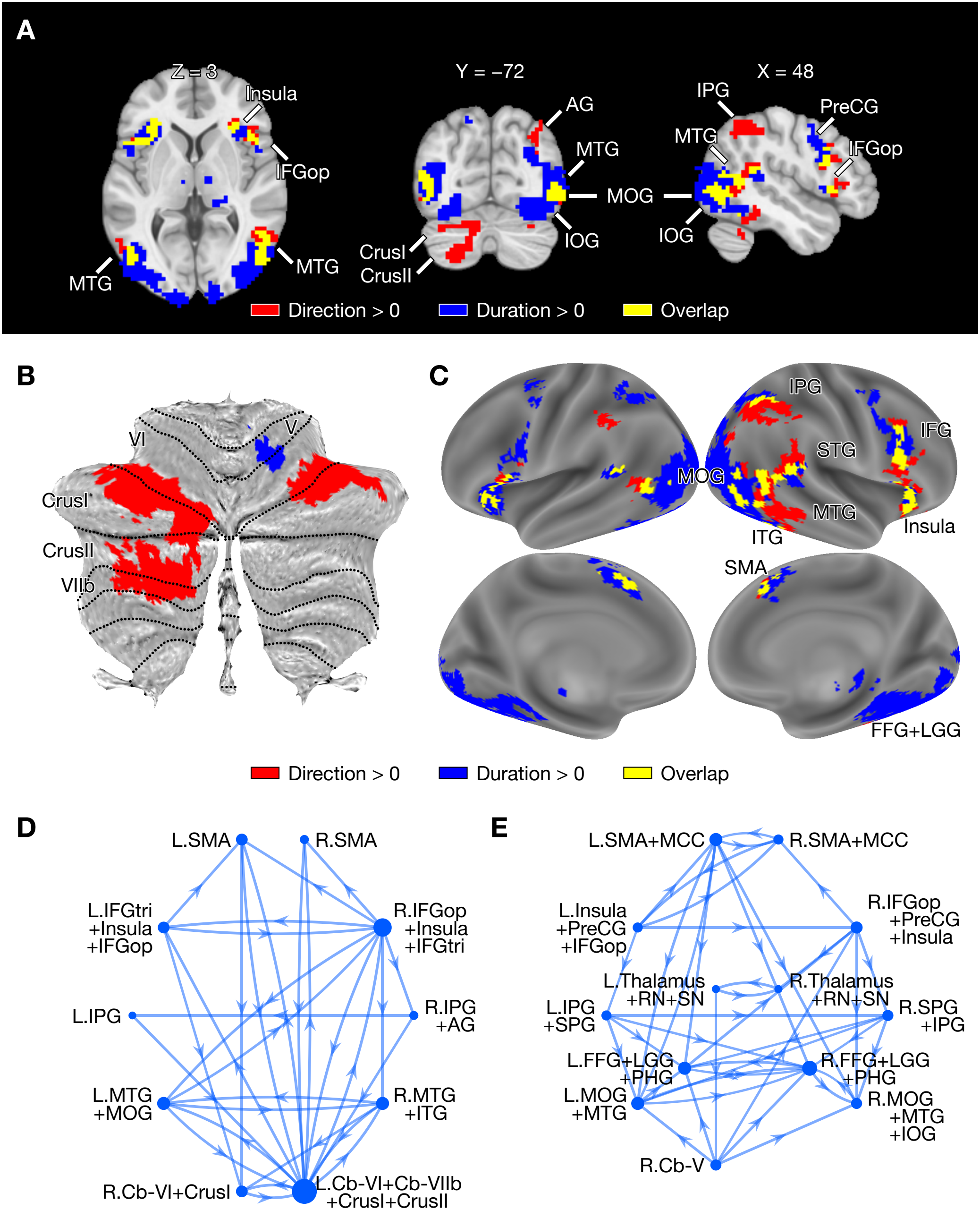
Task-related activation and directed functional connectivity. (A–C) *Direction > 0* (red), *Duration > 0* (blue), and their overlap (yellow), displayed in representative slices (A), a cerebellar flatmap (B), and inflated cortical surfaces (C). (D,E) MVGC networks for the direction and duration tasks, respectively. The top 30 (D) and 40 (E) significant connections are shown, ranked by the median Z value across the 16 participants. Node size increases linearly with the number of displayed incoming and outgoing connections, normalized by the sum of these counts across nodes. Connections indicate directed BOLD predictability surviving the group-level test with correction for multiple comparisons (Bonferroni correction); they do not establish direct anatomical projections. Cluster statistics and analysis procedures are provided in SI Appendix, Tables S2 and S4 and Materials and Methods.

### The direction-judgment network was lateralized, whereas the duration-judgment network was bilateral

Multivariate Granger causality (MVGC) analyses characterized directed functional interactions among 10 direction-task and 13 duration-task regions of interest (ROIs). The direction network was strongly lateralized: the left posterior cerebellar ROI had the highest total degree in the displayed network (degree = 15) and showed bidirectional interactions with right frontal–insular, bilateral temporal, and bilateral SMA regions (Fig. 4D). In contrast, the duration network was largely symmetrical, with highly connected ROIs distributed bilaterally across temporal, lingual–fusiform–parahippocampal, parietal, and inferior frontal regions. Bilateral subcortical nuclei, including the thalamus, red nucleus, and substantia nigra, also participated in this network (Fig. 4E). Inferior frontal regions were highly connected in both networks, consistent with a contribution shared by the two judgments.

### Evident reversed videos recruited supramarginal cortex and a focal posterior cerebellar region

The *Evident Reverse > Evident Forward* contrast identified bilateral MTG/ITG, right SMG/IPG/STG, left SMG/IPG, bilateral inferior frontal pars opercularis/precentral cortex (IFGop/PreCG) and left cerebellar VIIb/Crus II (Fig. 5A-C; SI Appendix, Table S5).

**Fig. 5.**
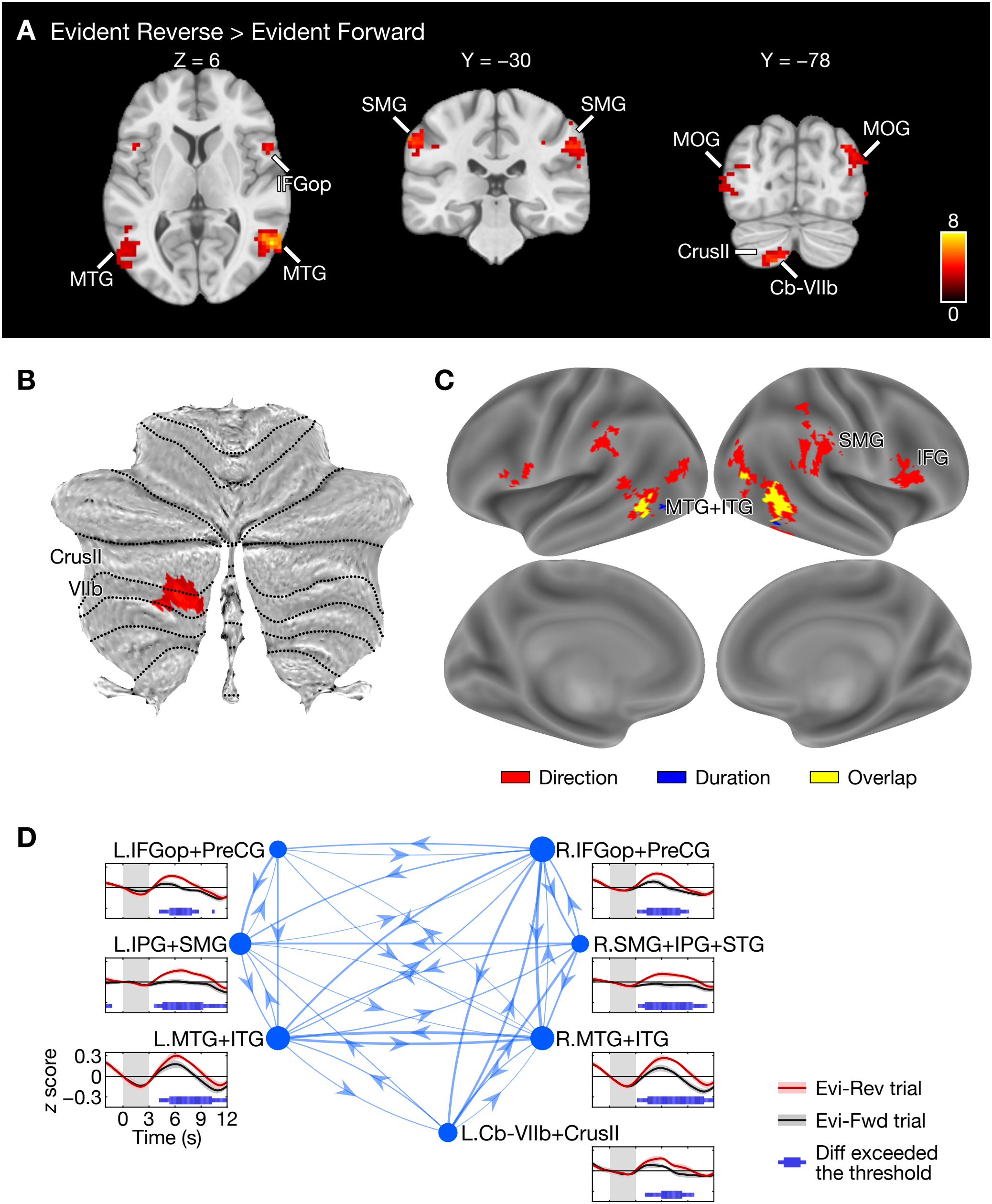
Responses associated with evident temporal reversal. (A-C) *Evident Reverse > Evident Forward* on representative slices (A), a cerebellar flatmap (B), and inflated cortical surfaces (C). The same *t*-value color scale (0–8) was used in (A) and (B). In (C), cortical *Evident Reverse > Evident Forward* clusters are shown for the direction group (red) and duration group (blue), with their overlap in yellow. (D) Directed functional interactions during evident reverse trials and mean event-related BOLD profiles for evident reverse (red) and evident forward (black) trials; shading indicates the standard error of the mean across 16 participants. Blue bars mark time points at which the reverse–forward difference exceeded the statistical threshold (thin bar, uncorrected *p* < 0.05; thick bar, uncorrected *p* < 0.01; one-sided paired t-tests). Cluster statistics are provided in SI Appendix, Table S5 for the direction group and Table S6 for the duration group.

During evident reverse trials, MVGC identified bidirectional interactions between the left cerebellar ROI and multiple cortical ROIs (Fig. 5D). Event-related BOLD profiles suggested earlier separation of evident reverse and evident forward responses in right MTG/ITG, right SMG/IPG/STG, and right IFGop/PreCG, followed by separation in their left hemisphere counterparts and in left VIIb/Crus II. Notably, SMG/IPG/STG responses remained nearly flat during evident forward trials (black) but increased during reversed trials (red). Thus, reversal enhanced responses in regions already associated with direction judgment while recruiting additional regions particularly responsive to violations of expected event dynamics. The focal left cerebellar VIIb/Crus II effect was distinct from the broader cerebellar recruitment during direction judgment.

The opposite, unmasked *Evident Forward > Evident Reverse* contrast revealed bilateral precuneus clusters, but these did not survive inclusive masking with *Evident Forward > 0*.

### Reversal sensitivity persisted only in MTG/ITG even when replay direction was task-irrelevant

We further examined the *Evident Reverse > Evident Forward* contrast in the duration group. Because the two tasks were assigned to separate groups, these participants had never been instructed to judge replay direction; they judged only whether each clip appeared longer or shorter than 3 s. This design therefore allowed us to test whether reversal-sensitive activity emerged without an explicit task set for temporal direction. The contrast still identified bilateral MTG/ITG, and these clusters largely overlapped with the bilateral temporal regions identified during direction judgment (yellow, Fig. 5C). In contrast, bilateral SMG/IPG, IFGop/PreCG, and left cerebellar VIIb/Crus II were not detected. Thus, reversal sensitivity in MTG/ITG was independent of explicit temporal-direction judgment, consistent with an automatic response to violations of expected event dynamics, whereas recruitment of the broader parietal, frontal, and cerebellar network depended on the explicit direction task.

## Discussion

Judging time’s direction preferentially recruited a right cerebral–left cerebellar network, contrasting with the more bilateral cortico-subcortical system engaged by duration judgment. The supplementary motor, thalamic, and frontal–insular components of the latter accord with established duration-timing systems (11–13, 15). Prominent medial occipitotemporal activity may additionally reflect the natural event content of our stimuli, which can influence subjective duration (16, 17).

The non-binomial distribution of duration responses is consistent with such content effects, although their basis remains to be established. We focus below on the direction-judgment network. Figure 6 elaborates the conceptual model in Fig. 1B by assigning candidate computations to its cortical and cerebellar components. In the absence of compelling evidence for reversal, “forward” appears to be the default judgment, as captured in our previous model by a higher baseline hazard rate for forward than for reverse responses (3). A cortical pathway evaluates observed events and forms a judgment, while a cerebellar loop predicts their evolution and receives errors that may guide updating.

**Fig. 6.**
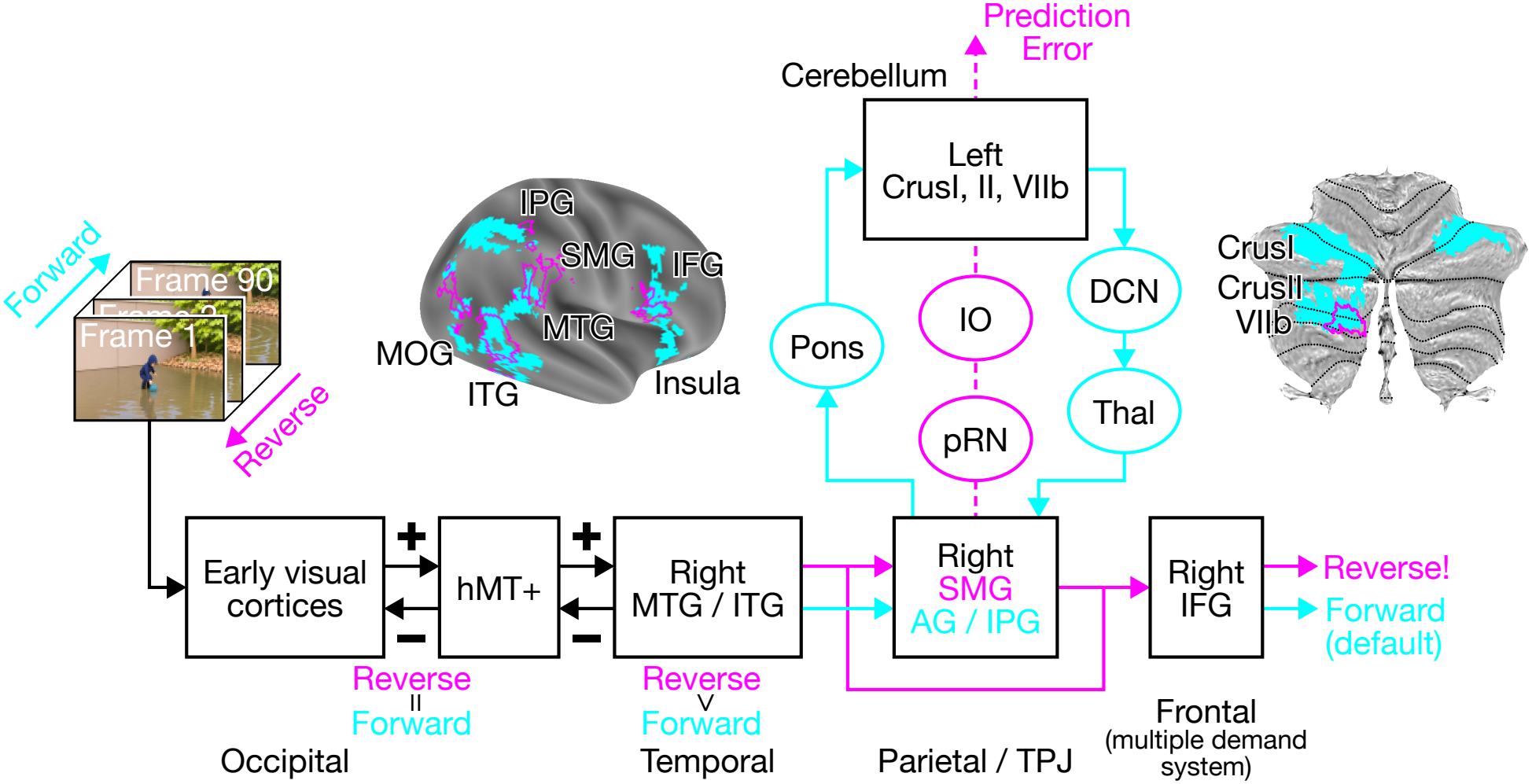
Putative cortical and cerebellar computations underlying temporal-direction judgment. The lower pathway evaluates observed event dynamics and conveys evidence toward an explicit direction judgment, while the upper loop predicts how the current event state will evolve. Candidate roles are assigned to MTG/ITG (detecting departures from event states predicted from past experience), AG/IPG (representing the evolving event state and providing input to the cerebellar loop), posterior cerebellum (predicting the forthcoming state), SMG (transforming mismatch signals into an explicit percept of temporal direction), and IFG (task-general judgment and response selection). Pontine, deep cerebellar, thalamic, parvocellular red-nucleus, and olivary relays indicate proposed anatomical routes. In the absence of compelling reversal evidence, forward is the default judgment.

### Sensitivity to time’s arrow emerges downstream of hMT+

We first ask where sensitivity to time’s arrow emerges along the visual hierarchy. Early visual cortices, including V1, V2, and V3, showed no significant activation in *Direction > 0* (Fig. 4). Because low-level visual motion was modeled separately by a motion-energy regressor, these areas showed no detectable task-related activity beyond that explained by the modeled visual motion. Processing specifically associated with temporal-direction judgment thus appears to emerge downstream of early visual cortex.

We next consider the right MTG/ITG clusters relative to the human MT+ complex (hMT+), which encompasses putative human homologues of macaque MT and MST (18). For a right-hemisphere comparison, the mean MNI coordinates reported by Pitzalis *et al.* (19) give [45, −71, 4] for broadly defined hMT+, [45, −80, −2] for putative MT, and [47, −69, 8] for an MST-like region (MST+). By comparison, our right MTG/ITG coordinates were [57, −60, 6] for *Evident Reverse > Evident Forward*, [57, −54, −15] for *Direction > Duration*, and [54, −45, −15] for *Direction > 0*. Their y coordinates form an ordered posterior-to-anterior sequence: putative MT (−80) → hMT+ (−71) → MST+ (−69) → *Evident Reverse > Evident Forward* (−60) → *Direction > Duration* (−54) → *Direction > 0* (−45). This ordering suggests that prediction-error detection and explicit temporal-direction judgment engage higher-order motion-sensitive regions in MTG/ITG, downstream of hMT+. In Fig. 6, the MTG/ITG box represents this proposed stage, where motion is evaluated against learned event dynamics to provide evidence about temporal direction.

Consistent with this view, Hasson *et al.* (20) found no significant difference in hMT+ responses to forward and reversed movies.

### Parallel pathways from MTG/ITG to parietal and frontal cortex

Our right MTG/ITG clusters lie in the middle-to-posterior temporal territory described by Xu *et al.* (21), whose posterior MTG is anatomically connected with both inferior frontal and inferior parietal regions, including IFG, SMG, and AG. Direct pathways from posterior MTG to IFG have been attributed mainly to the arcuate fasciculus, whereas pathways to SMG run through the arcuate or middle longitudinal fasciculus (21). In the present study, MTG/ITG, AG/IPG, and frontal–insular regions were recruited during direction judgment, whereas evident reversal additionally recruited bilateral SMG/IPG. In right MTG/ITG, SMG/IPG, and IFGop/PreCG, the BOLD responses to evident reverse and forward trials began to separate earlier than in their left counterparts and the left cerebellum (Fig. 5D). Together, this temporal pattern and the known anatomical connections are consistent with rapid transmission of reversal-related signals among right MTG/ITG, SMG/IPG, and IFG.

The inferior frontal response is unlikely to be specific to time’s arrow. Inferior frontal and anterior insular regions were active and highly connected during both direction and duration judgments (yellow in Fig. 4C). This is consistent with the multiple-demand system, which supports diverse cognitive tasks (22, 23). We therefore assign IFG a task-general decision or readout role in Fig. 6, rather than treating it as a dedicated temporal-direction representation.

### A parallel parieto-cerebellar pathway for prediction

A parallel pathway from MTG/ITG to posterior AG/IPG may provide the cerebellar loop with information about the evolving event state (Fig. 6). The posterior cerebellum may use this state information to predict what should happen next, extending the internal-model framework from motor control to external events (5, 6, 10). The crossed right cerebral–left cerebellar organization is compatible with established cerebro-cerebellar pathways through the pons and thalamus (24–28).

The parietal results further suggest distinct roles for posterior AG/IPG and SMG/IPG. Whereas posterior AG/IPG was recruited more generally during direction judgment, SMG/IPG responses were nearly flat for evident forward clips but increased markedly for reversed clips. We therefore interpret right SMG as a candidate site where violations of predicted dynamics are expressed as prediction-error signals. These SMG error signals may contribute not only to frontal judgment but also to updating predictions in the cerebellar loop (Fig. 6). Accordingly, Fig. 6 includes a putative teaching pathway through the parvocellular red nucleus and inferior olive, motivated by evidence that parvocellular red-nucleus error signals can drive reaching adaptation in macaques (29).

A related response to violations of simple physical expectations was reported in left SMG by Liu *et al.* (30). Their effect was left-lateralized, whereas ours was strongly right-dominant, possibly reflecting the difference between violations of specific physical rules in Liu *et al.* (30) and violations of the unfolding dynamics of natural events in the present study.

Hasson *et al.* (20) also reported stronger BOLD responses to reversed than forward action clips in the posterior lateral sulcus and temporo-parietal junction in a small control experiment with five participants. These effects were measured in ROIs defined from responses to longer movies. Their anatomical relationship with our MTG/ITG and SMG/IPG/STG clusters remains unclear.

### From temporal plausibility to conscious appreciation of time’s arrow

In macaques, posterior STS responds more strongly to natural videos played forward than in reverse, with no corresponding Reverse > Forward region (31). This suggests representation of normal event dynamics rather than detection of their violation. In contrast, bilateral human MTG/ITG responded more strongly to evident reversal even when temporal direction was irrelevant to the task, while SMG/IPG was additionally recruited during explicit direction judgment. Human temporal association cortex and inferior parietal cortex have expanded during evolution, with some regions lacking clear macaque homologues (21). We speculate that this expansion may have improved the ability to detect and interpret anomalies in how events unfold.

Long before reversed playback became possible, humans could imagine events unfolding backward and recognize them as contrary to experience. This capacity cannot have been learned from seeing reversed events themselves. However, detecting an anomaly in an event may have provided a cue to consider temporal reversal as a possibility. The SMG response during direction judgment suggests a possible role in this process. We propose that MTG/ITG detects deviations from expected event sequences, whereas SMG may help link these signals to the possibility of temporal reversal. The human percept of time’s arrow may therefore emerge in SMG from mismatch signals generated upstream in MTG/ITG. Whether SMG plays this proposed role remains to be tested.

## Conclusion

The present study distinguishes the neural systems used to judge time’s direction and duration and identifies a crossed right cerebral–left cerebellar network involved in temporal-direction judgment. MTG/ITG responded to evident reversal even when temporal direction was irrelevant to the task, whereas SMG was additionally recruited when direction was explicitly judged. Together with cerebellar involvement in predictive processing, these findings suggest a hierarchy in which departures from expected event dynamics are detected automatically and then transformed into an explicit percept of temporal direction. We propose that the human percept of time’s arrow emerges in SMG from mismatch signals generated upstream in MTG/ITG.

## Materials and Methods

### Participants and task

Thirty-two healthy right-handed adults (23 men, 9 women; 20–35 years) with normal or corrected-to-normal vision participated with written informed consent. The study was approved by the Ethical Review Board of the University of Osaka, Graduate School of Frontier Biosciences. Participants performed direction or duration judgment (n = 16 per group). They viewed 120 silent clips from the Moments in Time dataset (32): 66 evident and 54 ambiguous clips classified in an independent study (3). Every clip lasted 3 s and was presented once forward and once in reverse across five runs. Each run comprised 50 trials: 48 main trials and two dummy trials. Each trial comprised 1–2 s fixation, the video, a 2-s blank interval, and a response-cue beep (Fig. 1A). The right middle finger was used to indicate forward playback or a duration longer than 3 s, and the right index finger to indicate reverse playback or a duration shorter than 3 s. Stimuli and response timing were identical between groups. Detailed acquisition and behavioral procedures are provided in SI Appendix, Materials and Methods.

### MRI acquisition and preprocessing

Whole-brain BOLD images were acquired with a 3-T Siemens MAGNETOM Prisma using multiband EPI (TR = 1 s, TE = 30 ms, 3-mm isotropic voxels, 52 slices, multiband factor = 4). Data were preprocessed with fMRIPrep 25.2.3 (33), including field-map-based distortion correction, head-motion correction, slice-timing correction, anatomical coregistration, and normalization to MNI152NLin2009cAsym space at 3-mm isotropic resolution. Images were then smoothed in SPM12 with a 4-mm full-width-at-half-maximum Gaussian kernel.

### Activation analyses

Two general linear models (GLMs) were fitted using MATLAB R2024b and SPM12. In GLM 1, video periods were modeled according to the reported response (*Forward*/*Reverse* or *Long*/*Short*). The two response estimates were averaged within each participant and used for *Direction* > 0, *Duration* > 0, and between-task contrasts. In GLM 2, video periods were modeled by video category and playback direction (*Evident Forward*, *Evident Reverse*, *Ambiguous Forward*, and *Ambiguous Reverse*) and were used to assess *Evident Reverse > Evident Forward* separately in each group. In both models, video-period, motion-energy, fixation, auditory-cue, saccade, and blink regressors were convolved with the canonical hemodynamic response function. Six head-motion parameters were included separately as nuisance regressors without convolution. Run-specific estimates were averaged within participants.

One-sample *t* tests assessed Direction > 0 and Duration > 0, and independent two-sample *t* tests compared tasks. Paired *t* tests assessed Evident Reverse > Evident Forward separately in each group. Cluster-forming thresholds were uncorrected *P* < 0.001 for Direction > 0 and Duration > 0 and *P* < 0.005 for comparisons between conditions. For each A > B contrast, voxels were retained only if they also met the A > 0 criterion in a one-sample *t* test at uncorrected *P* < 0.05. Clusters were selected at peak-level or cluster-level FWE-corrected *P* < 0.05. Behavioral d′ and bias, image acquisition, all thresholding details, and the reported cluster statistics are given in SI Appendix, Materials and Methods and Tables S1–S6.

### Connectivity and BOLD time courses

MVGC analyses (34) were performed among regions of interest (ROIs) defined from the Direction > 0, Duration > 0, and direction-group Evident Reverse > Evident Forward maps. Clusters were manually merged or divided along anatomical boundaries where needed (SI Appendix, Tables S2, S4, and S5). One-sided sign tests assessed whether the median *Z* value across participants exceeded zero, with Bonferroni correction across directed connections within each network. Mean BOLD time courses were also calculated for each condition in the Evident Reverse > Evident Forward ROIs. Detailed acquisition, behavioral, eye-tracking, GLM, connectivity, and time-course methods are provided in SI Appendix, Materials and Methods.

## Data, Materials, and Software Availability

Data and analysis code supporting the findings of this study will be deposited in a public repository and made available upon publication. Repository information and persistent identifiers will be provided before publication.

## Use of Generative AI

ChatGPT (OpenAI, GPT-6) was used to assist with literature searches, manuscript organization, drafting, and English editing. All AI-assisted outputs were reviewed and verified by the authors, who take full responsibility for the final manuscript.

## Acknowledgments

This study was supported by MEXT KAKENHI Grant Nos. 18H05520, 23K17462, and 25H01145 to S.K.

## Author Contributions

N.H., K.W., and S.K. conceived the study. N.H. collected the data. N.H., R.T., and S.K. analyzed the data. N.H. and S.K. drafted the manuscript. All authors revised and approved the final manuscript.

## Competing Interests

The authors declare no competing interest.

## Supplementary Materials and Methods

### Participants and experimental design

Thirty-two healthy adults (23 men and 9 women; 20–35 years) participated. All were right-handed, had normal or corrected-to-normal vision, and reported no history of neurological disorders. Separate groups performed the direction-judgment and duration-judgment tasks (*n* = 16 each). All participants provided written informed consent, and the study was approved by the Ethical Review Board of the University of Osaka, Graduate School of Frontier Biosciences.

Participants viewed 120 silent clips from the Moments in Time dataset (1): 66 evident and 54 ambiguous clips classified in an independent behavioral study (2). In that study, playback direction was judged correctly by all observers for the evident clips, whereas the overall proportion of correct judgments was 0.5 or less for the ambiguous clips. Each clip contained 90 frames at 30 frames/s and lasted 3 s. Videos (600 × 340 pixels) were projected at 60 Hz onto a screen 79 cm from the eyes and viewed through a mirror. They subtended 11° × 6.5° of visual angle.

Each trial began with fixation for 1–2 s, followed by forward (frames 1–90) or reversed (frames 90–1) video playback, a 2-s blank interval, and a beep prompting a button response. Participants used the right middle finger to report forward playback or a duration longer than 3 s and the right index finger to report reversed playback or a duration shorter than 3 s. All videos lasted exactly 3 s. Participants in the duration group were never instructed to judge playback direction. Each participant viewed every main clip once in each playback direction, giving 240 main trials in randomized order across five runs. Each run lasted 448–491 s and contained 50 trials: 48 main trials and two additional trials presenting dummy videos, one at the beginning and one at the end. Stimuli were presented using MATLAB 2015b and Psychtoolbox 3.0.15 (3–5).

### Behavioral analysis

For each clip, *p*(*f*|*f*) and *p*(*r*|*r*) were calculated across the 16 participants in the direction group. These values are the probabilities of reporting forward given forward playback and reverse given reversed playback, respectively. Discrimination and forward response bias were defined as

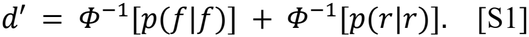

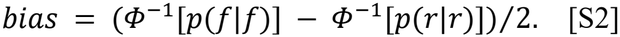

Here, *Φ*⁻¹ is the inverse standard normal cumulative distribution function. Positive bias indicates a preference for forward responses. Proportions of 0 and 1 were replaced by 0.01 and 0.99 before calculating the indices for each clip. For the vertical reference lines in Fig. 2B and C, the same equations were applied to the mean adjusted response probabilities.

For duration judgment, we counted the participants who reported longer than 3 s for each of the 240 combinations of video and playback direction. Expected frequencies were calculated by multiplying the probabilities from a binomial distribution with *n* = 16 and *p* = 0.5 by 240. Observed and expected frequencies were compared using Pearson’s χ² goodness-of-fit test (MATLAB chi2gof), with both parameters fixed and a minimum expected frequency of 5. Counts of 0–4 and 12–16 were pooled within each tail, while counts of 5–11 remained separate. This gave nine bins for the goodness-of-fit test, with 8 degrees of freedom. Figure 2D shows the original 17 bins without pooling.

Reaction times were measured from beep onset. Trials were pooled across the five runs to calculate one median reaction time per participant. These medians were compared between groups using a two-sided Wilcoxon rank-sum test and displayed as box plots in Fig. 2E.

### MRI and eye-tracking acquisition

MRI data were acquired on a 3-T MAGNETOM Prisma scanner (Siemens). Whole-brain BOLD images were acquired using multiband gradient-echo EPI with TR = 1,000 ms, TE = 30 ms, flip angle = 60°, field of view = 192 mm, 52 slices, 3-mm slice thickness, 3-mm isotropic voxels, and multiband factor = 4. Phase-difference field maps were acquired using a two-dimensional dual-echo gradient-echo sequence (TR = 753 ms; TE1 = 4.92 ms; TE2 = 7.38 ms; flip angle = 90°; field of view = 192 mm; 52 slices; 3-mm isotropic voxels). Across the five runs, participants had a mean of 2,328 functional volumes (range, 2,279–2,379).

T1-weighted anatomical images were acquired with TR = 1,900 ms, TE = 3.37 ms, flip angle = 9°, field of view = 256 mm, and 1-mm isotropic voxels. Eye position and pupil diameter were recorded at 60 Hz using a nonmagnetic infrared camera (NAC Image Technology).

### Eye movements and pupil responses

Eye position and pupil diameter were estimated by ellipse fitting using the Pupillary Image Processing Software (PiPS; 6), followed by custom MATLAB R2024b processing. Gaze positions were calibrated and converted to degrees of visual angle. Saccade candidates were detected from eye-movement speed using participant-specific thresholds, and possible blinks were identified from missing pupil estimates or failures of ellipse fitting. All eye-camera recordings were inspected frame by frame, and false saccade and blink detections and obvious tracking artifacts were corrected manually.

### MRI preprocessing

Anatomical and functional data were preprocessed with fMRIPrep 25.2.3 (7). Anatomical processing included intensity nonuniformity correction, brain extraction, tissue segmentation, and normalization to the MNI152NLin2009cAsym template distributed through TemplateFlow (8). Functional processing included head-motion correction, field-map-based susceptibility distortion correction, slice-timing correction, and BOLD-to-T1-weighted coregistration. BOLD images were resampled to MNI152NLin2009cAsym space at the original EPI resolution of 3 mm isotropic. They were then smoothed in SPM12 with an isotropic 4-mm full-width-at-half-maximum Gaussian kernel.

### Participant-level general linear models

Two voxelwise GLMs were fitted for each participant and run using SPM12 and MATLAB R2024b. In the response-based model (GLM 1), video periods were classified according to the participant’s reported judgment: *Forward* or *Reverse* in the direction group, and *Long* or *Short* in the duration group. Trials without a response were omitted from these response regressors. In the video-category-based model (GLM 2), video periods were classified independently of the participant’s response as *Evident Forward*, *Evident Reverse*, *Ambiguous Forward*, or *Ambiguous Reverse*, according to the independent stimulus classification and actual playback direction. Dummy trials were included in GLM 1 but excluded from GLM 2.

In both models, video periods were represented by 3-s boxcars aligned to video onset. Video motion energy was included as a separate regressor to account for low-level visual motion. Motion energy was calculated with motion_energy_matlab (9) at the video frame rate (30 Hz). Additional regressors modeled fixation, auditory cues, saccades, and blinks as zero-duration events. Video, motion-energy, fixation, cue, saccade, and blink regressors were convolved with the SPM canonical hemodynamic response function. Six head-motion parameters—translations along and rotations about the *x*, *y*, and *z* axes—were included as nuisance regressors.

During GLM estimation, data were high-pass filtered with a 128-s cutoff, and temporal autocorrelation was modeled using FAST. For each participant, beta estimates for each condition were averaged voxelwise across the five runs before second-level analyses.

### Group contrasts and thresholding

For task analyses, the two response coefficients from GLM 1 were averaged within each participant as (*β₁* + *β₂*)/2, yielding one task-effect image per participant. One-sample *t* tests assessed *Direction* > 0 and *Duration* > 0 within each group (*n* = 16 each; Fig. 4). Independent two-sample *t* tests assessed *Direction* > *Duration* and *Duration* > *Direction* (Fig. 3). For GLM 2, *Evident Reverse* and *Evident Forward* estimates were compared using paired *t* tests separately in each task group, with conditions paired within participant (*n* = 16 per group; Fig. 5). The opposite contrast, *Evident Forward* > *Evident Reverse*, was also examined in the direction group.

A common thresholding procedure was applied to all activation maps. Clusters were formed at uncorrected *P* < 0.001 for *Direction* > 0 and *Duration* > 0 and at *P* < 0.005 for comparisons between conditions. For each *A* > *B* contrast, voxels were retained only if they also met the *A* > 0 criterion in a one-sample *t* test at uncorrected *P* < 0.05. Thus, *Direction* > *Duration* and *Duration* > *Direction* were inclusively masked by *Direction* > 0 and *Duration* > 0, respectively. *Evident Reverse* > *Evident Forward* was masked by *Evident Revers*e > 0 in the same group; the opposite contrast was masked by *Evident Forward* > 0. A cluster was retained if at least one peak survived peak-level familywise error (FWE) correction at *P* < 0.05 or the cluster survived cluster-level FWE correction at *P* < 0.05. Statistical inference and ROI definitions were based on volumetric maps in MNI152NLin2009cAsym space.

### ROI definition and BOLD time courses

Regions of interest (ROIs) were defined from the FWE-thresholded group maps by merging and subdividing clusters where appropriate. Small neighboring clusters were merged. Large clusters of approximately 600 voxels or more were subdivided at visible constrictions, at the midsagittal plane (*x* = 0) when they extended across both hemispheres, and at the cerebrum-cerebellum boundary. These ROI sets were used for multivariate Granger causality analysis (MVGC).

For *Direction* > 0, the nine clusters in Table S2 yielded 10 ROIs after the 659-voxel cluster was divided into right MTG/ITG and right cerebellar VI/Crus I. For *Duration* > 0, the 15 clusters in Table S4 yielded 13 ROIs after the 3,332-voxel cluster was divided into five parts and regions sharing superscript numbers 1–4 were merged. The seven regions in Table S5 defined the direction-group *Evident Reverse* > *Evident Forward* ROI set (Fig. 5D).

Regional BOLD time series for both MVGC and event-related analyses were extracted from the smoothed preprocessed images. Within each participant, voxel time series were high-pass filtered with a 128-s cutoff and standardized to zero mean and unit standard deviation. The standardized signals were then averaged across voxels within each ROI.

For the event-related time courses in Fig. 5D, signals from the direction-group *Evident Reverse* > *Evident Forward* ROIs were linearly interpolated at 0.1-s intervals and sampled at 1-s intervals from −2 to 12 s relative to video onset, yielding 15 time points per trial. Trials were averaged within each participant separately for *Evident Reverse* and *Evident Forward* presentations. These participant means were then used to calculate the group mean and SEM (*n* = 16). For display, each condition’s group mean trace was shifted to zero at video onset by subtracting its value at that time.

At each of the 15 time points, *Evident Reverse* and *Evident Forward* responses were compared across participants using a one-sided paired *t* test. Blue bars in Fig. 5D indicate uncorrected *P* < 0.05 (thin) or *P* < 0.01 (thick). No correction was applied across time points or ROIs.

### Multivariate Granger causality analysis

MVGC was performed using the Multivariate Granger Causality Toolbox (10) and the regional time series described above. ROI time series were assigned to the midpoint of each TR and linearly interpolated at 0.1-s intervals. For each trial, samples were taken at the nearest interpolated time points from −10 to +15 s relative to video onset, yielding 26 samples at 1-s intervals. Samples falling outside the run were set to zero. The 48 main trials from each of the five runs were concatenated along the trial dimension to form a 240-trial multi-trial array. The *Direction* > 0 and *Duration* > 0 analyses used all 240 main trials per participant in each group. The *Evident Reverse* > *Evident Forward* ROI analysis used the 66 evident reverse trials per participant in the direction group.

For all three networks, model order was selected separately for each participant from orders 1–5 using the Akaike information criterion, calculated with the toolbox’s LWR estimator. A multi-trial vector autoregressive model of the selected order was then fitted by ordinary least squares. Time-domain pairwise-conditional Granger causality values were calculated from the model autocovariance sequence, conditioning on all other ROIs in the network. The autocovariance lag limit was determined automatically.

Participant-level *P* values were calculated under the null hypothesis of zero Granger causality using the *F*-test option in “mvgc_pval”. Each test specified one source ROI, one target ROI, and *N* − 2 conditioning ROIs, where *N* was the number of ROIs in the fitted network. Finite *P* values below 10⁻¹⁶ were set to 10⁻¹⁶ before conversion to standard normal scores:

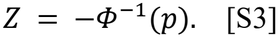

For each directed connection, a one-sided exact sign test assessed whether the median *Z* value across participants was greater than zero. *Z* values equal to zero were omitted from the sign test. All off-diagonal Z values entering these tests were finite. Bonferroni correction was applied across all *N*(*N* − 1) possible directed pairs within each network, with familywise α = 0.05: 90 pairs for Direction > 0 (*N* = 10), 156 for Duration > 0 (*N* = 13), and 42 for the Evident Reverse > Evident Forward ROIs (*N* = 7).

Significant connections were ranked by their median *Z* value across the 16 participants. Figure 4D shows the top 30 connections for *Direction* > 0, and Fig. 4E shows the top 40 for *Duration* > 0. Figure 5D shows all 33 significant connections among the seven *Evident Reverse* > *Evident Forward* ROIs. Thus, the top 30 and 40 connections were selected for display after significance testing. Node size increased with the number of displayed incoming and outgoing connections (total degree), normalized by the sum of degrees across all nodes in the displayed network.

### Visualization and overlap maps

For cortical visualization, thresholded volumetric *t* maps were transformed from MNI152NLin2009cAsym to MNI152NLin6Asym space using ANTs antsApplyTransforms within the fMRIPrep 25.2.3 container. The TemplateFlow transform tpl-MNI152NLin6Asym_from-MNI152NLin2009cAsym_mode-image_xfm.h5 was applied with nearest-neighbor interpolation, using the 1-mm MNI152NLin6Asym T1-weighted template as the reference. Connectome Workbench then mapped the transformed maps to the left and right fs32k midthickness surfaces distributed with Functional_Fusion. The enclosing-voxel method (-enclosing) assigned each vertex the value of the voxel containing it. The resulting surface maps were displayed on inflated surfaces with corresponding vertices.

For cerebellar visualization, maps were transformed from MNI152NLin2009cAsym to MNI152NLin6Asym space with antsApplyTransforms and the same TemplateFlow transform. They were then converted to SUIT space with suit_mni2suit in the MATLAB SUIT toolbox (version 3.7), using the default nearest-neighbor interpolation (Interp = 0). Maps were projected with suit_map2surf using the SUIT-space surfaces and default sampling and aggregation settings, then displayed with suit_plotflatmap (11) and SUIT lobular borders (12). These transformations were used only for visualization. Statistical inference was performed in the original volumetric analysis space.

Colors in Figs. 4 and 5C distinguish the thresholded maps and their overlap, as described in the figure legends. Overlap maps were descriptive; no additional statistical tests were performed on the surfaces.

---

**Table S1.** Regions identified by Direction > Duration, masked by Direction > 0. Independent two-sample *t* test; *n* = 16 per group. Coordinates are in millimeters in MNI152NLin2009cAsym space; voxels are 3 mm isotropic. *T* values and peak *P* values refer to the listed peak. Clusters were selected at peak-level or cluster-level FWE-corrected *P* < 0.05. Values shown as 0 reflect numerical reporting precision.

| Region name | R/L | MNI coordinate (mm) |  |  | Cluster size | *T* | *p* (FWE-peak) | *p* (FWE-cluster) |
|  |  | X | Y | Z |  |  |  |  |
|---|---|---|---|---|---|---|---|---|
| AG + IPG | R | 42 | -75 | 39 | 361 | 7.1 | 0.0031 | 1.9E-08 |
| CrusI + CrusII | L | -27 | -66 | -33 | 175 | 5.5 | 0.25 | 1.0E-04 |
| ITG + MTG | R | 57 | -54 | -15 | 172 | 4.7 | > 0.9 | 1.2E-04 |

AG, angular gyrus; CrusI, cerebellar crus I; CrusII, cerebellar crus II; IPG, inferior parietal gyrus; ITG, inferior temporal gyrus; MTG, middle temporal gyrus.

**Table S2.** Regions identified by Direction > 0. One-sample *t* test; *n* = 16. The 659-voxel cluster was divided into two ROIs for MVGC. Indented rows show these subdivisions, with voxel counts in parentheses. Statistics refer to the parent cluster; the subdivisions were not tested separately. All other conventions are as in Table S1.

| Region name | R/L | MNI coordinate (mm) |  |  | Cluster size | *T* | *p* (FWE-peak) | *p* (FWE-cluster) |
|  |  | X | Y | Z |  |  |  |  |
|---|---|---|---|---|---|---|---|---|
| Large cluster |  | 30 | -60 | -30 | 659 | 8.7 | 0.013 | 0 |
| ├ MTG + ITG | R | 54 | -45 | -15 | (568) |  |  |  |
| └ Cb-VI + CrusI | R | 30 | -60 | -30 | (91) |  |  |  |
| IPG + AG | R | 33 | -51 | 39 | 357 | 7.6 | 0.064 | 2.2E-16 |
| Cb-VI + Cb-VIIb + CrusI + CrusII | L | -33 | -60 | -30 | 280 | 10.6 | 9.4E-04 | 8.5E-14 |
| IFGop + Insula + IFGtri | R | 48 | 15 | 0 | 244 | 7.5 | 0.078 | 1.7E-12 |
| MTG + MOG | L | -54 | -48 | 18 | 147 | 6.1 | 0.88 | 1.2E-08 |
| IFGtri + Insula + IFGop | L | -45 | 18 | 3 | 105 | 8.2 | 0.026 | 1.0E-06 |
| IPG | L | -54 | -51 | 48 | 42 | 5.3 | > 0.9 | 0.0032 |
| SMA | L | -9 | 9 | 51 | 38 | 5.6 | > 0.9 | 0.0060 |
| SMA | R | 9 | 21 | 48 | 29 | 6.8 | 0.27 | 0.026 |

AG, angular gyrus; Cb-VI, cerebellar lobule VI; Cb-VIIb, cerebellar lobule VIIb; CrusI, cerebellar crus I; CrusII, cerebellar crus II; IFGop, inferior frontal gyrus pars opercularis; IFGtri, inferior frontal gyrus pars triangularis; Insula, insula; IPG, inferior parietal gyrus; ITG, inferior temporal gyrus; MOG, middle occipital gyrus; MTG, middle temporal gyrus; SMA, supplementary motor area.

**Table S3.** Regions identified by Duration > Direction, masked by Duration > 0. Independent two-sample *t* test; *n* = 16 per group. Three anatomical subdivisions are listed for the 1,068-voxel cluster, with voxel counts in parentheses. Statistics refer to the parent cluster. This contrast was not used to define an MVGC network. All other conventions are as in Table S1.

| Region name | R/L | MNI coordinate (mm) |  |  | Cluster size | *T* | *p* (FWE-peak) | *p* (FWE-cluster) |
|  |  | X | Y | Z |  |  |  |  |
|---|---|---|---|---|---|---|---|---|
| Large cluster |  | -9 | -87 | -9 | 1068 | 5.7 | 0.12 | 0 |
| ├ MOG + LGG + FFG | L | -9 | -87 | -9 | (460) |  |  |  |
| ├ MOG + LGG + CAL | R | 6 | -87 | -6 | (459) |  |  |  |
| └ FFG | R | 30 | -42 | -18 | (149) |  |  |  |
| SMA + SFG | L | -15 | 6 | 57 | 72 | 5.4 | 0.31 | 0.048 |

CAL, calcarine cortex; FFG, fusiform gyrus; LGG, lingual gyrus; MOG, middle occipital gyrus; SFG, superior frontal gyrus; SMA, supplementary motor area.

**Table S4.** Regions identified by Duration > 0. One-sample *t* test; *n* = 16. The 3,332-voxel cluster was divided into five parts, shown as indented rows with voxel counts in parentheses. Regions with the same superscript number (1–4) were merged for MVGC, giving 13 ROIs after all divisions and mergers. Statistics for subdivisions refer to the parent cluster. All other conventions are as in Table S1.

| Region name | R/L | MNI coordinate (mm) |  |  | Cluster size | *T* | *p* (FWE-peak) | *p* (FWE-cluster) |
|  |  | X | Y | Z |  |  |  |  |
|---|---|---|---|---|---|---|---|---|
| Large cluster |  | -48 | -84 | 12 | 3332 | 12.2 | 1.5E-04 | 0 |
| ├ MOG + MTG + IOG | R | 48 | -75 | -3 | (1081) |  |  |  |
| ├ MOG + MTG<sup>1</sup> | L | -48 | -84 | 12 | (841) |  |  |  |
| ├ FFG + LGG + PHG | R | 30 | -39 | -15 | (769) |  |  |  |
| ├ FFG + LGG + PHG | L | -21 | -81 | -9 | (618) |  |  |  |
| └ Cb-V | R | 15 | -51 | -21 | (23) |  |  |  |
| Insula + IFGop + IFGtri<sup>2</sup> | L | -30 | 27 | 3 | 198 | 11.0 | 6.3E-04 | 1.1E-10 |
| PreCG + IFGop<sup>3</sup> | R | 36 | 12 | 27 | 179 | 7.6 | 0.069 | 6.1E-10 |
| SMA + MCC | L | -6 | 18 | 42 | 139 | 8.0 | 0.037 | 3.0E-08 |
| Insula + IFGop + IFGtri<sup>3</sup> | R | 33 | 24 | 0 | 123 | 9.2 | 0.0059 | 1.6E-07 |
| SMA + MCC | R | 6 | 15 | 48 | 79 | 7.6 | 0.071 | 2.3E-05 |
| SPG + IPG | R | 27 | -66 | 48 | 78 | 6.4 | 0.50 | 2.6E-05 |
| Thalamus + RN + SN | R | 21 | -30 | -3 | 77 | 8.0 | 0.035 | 2.9E-05 |
| PreCG + IFGop<sup>2</sup> | L | -48 | 9 | 24 | 71 | 6.1 | 0.86 | 6.2E-05 |
| STG + MTG<sup>1</sup> | L | -60 | -48 | 15 | 46 | 5.9 | > 0.9 | 0.0019 |
| IPG + SPG<sup>4</sup> | L | -33 | -51 | 57 | 46 | 4.8 | > 0.9 | 0.0019 |
| PreCG + MFG<sup>2</sup> | L | -30 | -3 | 51 | 40 | 5.0 | > 0.9 | 0.0046 |
| PreCG<sup>2</sup> | L | -54 | -3 | 51 | 38 | 5.8 | > 0.9 | 0.0062 |
| SPG<sup>4</sup> | L | -12 | -78 | 54 | 28 | 6.1 | 0.86 | 0.032 |
| Thalamus + RN + SN | L | -9 | -15 | 0 | 26 | 6.5 | 0.46 | 0.045 |

Cb-V, cerebellar lobule V; FFG, fusiform gyrus; IFGop, inferior frontal gyrus pars opercularis; IFGtri, inferior frontal gyrus pars triangularis; Insula, insula; IOG, inferior occipital gyrus; IPG, inferior parietal gyrus; LGG, lingual gyrus; MCC, midcingulate cortex; MFG, middle frontal gyrus; MOG, middle occipital gyrus; MTG, middle temporal gyrus; PHG, parahippocampal gyrus; PreCG, precentral gyrus; RN, red nucleus; SMA, supplementary motor area; SN, substantia nigra; SPG, superior parietal gyrus; STG, superior temporal gyrus.

**Table S5.** Regions identified by Evident Reverse > Evident Forward in the direction group, masked by Evident Reverse > 0. Paired *t* test; *n* = 16. All other conventions are as in Table S1.

| Region name | R/L | MNI coordinate (mm) |  |  | Cluster size | *T* | *p* (FWE-peak) | *p* (FWE-cluster) |
|  |  | X | Y | Z |  |  |  |  |
|---|---|---|---|---|---|---|---|---|
| MTG + ITG | R | 57 | -60 | 6 | 397 | 8.2 | 0.025 | 8.0E-12 |
| MTG + ITG | L | -54 | -60 | -6 | 307 | 6.5 | 0.41 | 9.8E-10 |
| SMG + IPG + STG | R | 60 | -42 | 45 | 236 | 6.6 | 0.39 | 6.1E-08 |
| IPG + SMG | L | -57 | -33 | 45 | 119 | 6.0 | > 0.9 | 1.7E-04 |
| IFGop + PreCG | R | 54 | 15 | 18 | 113 | 5.6 | > 0.9 | 2.6E-04 |
| IFGop + PreCG | L | -60 | 15 | 12 | 70 | 5.6 | > 0.9 | 0.0097 |
| Cb-VIIb + CrusII | L | -15 | -78 | -51 | 56 | 5.2 | > 0.9 | 0.036 |

Cb-VIIb, cerebellar lobule VIIb; CrusII, cerebellar crus II; IFGop, inferior frontal gyrus pars opercularis; IPG, inferior parietal gyrus; ITG, inferior temporal gyrus; MTG, middle temporal gyrus; PreCG, precentral gyrus; SMG, supramarginal gyrus; STG, superior temporal gyrus.

**Table S6.** Regions identified by Evident Reverse > Evident Forward in the duration group, masked by Evident Reverse > 0. Paired *t* test; *n* = 16. All other conventions are as in Table S1.

| Region name | R/L | MNI coordinate (mm) |  |  | Cluster size | *T* | *p* (FWE-peak) | *p* (FWE-cluster) |
|  |  | X | Y | Z |  |  |  |  |
|---|---|---|---|---|---|---|---|---|
| MTG + ITG | R | 54 | -66 | 3 | 105 | 5.2 | > 0.9 | 0.0013 |
| MTG + ITG | L | -54 | -63 | 3 | 84 | 5.9 | > 0.9 | 0.0065 |

ITG, inferior temporal gyrus; MTG, middle temporal gyrus.

## Notes

### Competing Interest Statement

The authors have declared no competing interest.

